# COMPARATIVE GENOMICS REVEALS CANDIDATE MARKERS ASSOCIATED WITH SOMATIC CELL COUNT IN *AEROCOCCUS URINAEEQUI* FROM DAIRY COWS

**DOI:** 10.64898/2026.12.16.774556

**Authors:** Zhangbin Cai, Kaylee D. Rich, Valérie Dagenais, Maia Sinkins, Ngoc Sang Nguyen, Zhixuan Feng, Éric Brouillette, Simon Dufour, François Malouin, Jeroen De Buck, Jennifer Ronholm

## Abstract

*Aerococcus urinaeequi* is frequently isolated from bovine milk samples, yet its ecological role in the mammary gland (MG) and its relationship to udder health remain poorly understood. In the literature, several studies have identified *A. urinaeequi* as a beneficial member of the bovine udder microbiome, while other studies have correlated its presence with subclinical mastitis and hypothesized that it may be a mammary pathogen. In this study, we hypothesized that genomic differences at the subspecies level may underlie the differences in inflammation observed in the MG in cattle colonized by *A. urinaeequi*. To investigate this hypothesis, we used comparative genomics to characterize and compare 71 *A. urinaeequi* isolates from dairy cows with low (< 25,000 cells/mL; 42 isolates), medium (25,000 ≤ SCC ≤ 200,000 cells/mL; 15 isolates), and high (> 200,000 cells/mL; 14 isolates) somatic cell counts (SCCs). Whole genome sequencing data revealed substantial intraspecies diversity, with an open pangenome comprising 2,877 orthogroups (OGs), including 1,477 core and 1,400 accessory OGs. Core genome phylogeny and accessory genome analyses showed partial concordance, with Group A composed exclusively of low and medium SCC isolates and forming a coherent accessory genome cluster. Screening of accessory functional features showed broad conservation of *clpP*, *vanT* and *vanY*, whereas other antimicrobial resistance genes, putative virulence factors, and bacteriocin genes were unevenly distributed and did not clearly separate isolates by SCC category. Machine learning analyses using Random Forest and elastic net identified complementary sets of OGs that distinguished SCC categories. Across both analyses, several markers enriched in low SCC isolates were linked to carbohydrate catabolism, sugar processing, substrate transport, and broader metabolic functions. In contrast, some OGs depleted in low SCC isolates included genes associated with mobile elements, stress response, and genome plasticity. No clear virulence factors were identified to suggest that a pathotype of *A. urinaeequi* exists. Instead, these findings suggest that some differences in *A. urinaeequi* found in high and low SCC milk samples may reflect their ability to survive in a highly inflammatory environment – rather than being the cause of that inflammation.

**Data Summary:** Whole genome sequence raw reads and assembled genomes were deposited in the NCBI Sequence Read Archive (SRA) and NCBI WGS Batch, respectively, under Bioproject PRJNA1437137.

**Impact Statement:** This study investigated the hypothesis that conflicting evidence in the literature, some suggesting that *A. urinaeequi* is beneficial to udder health while other reports suggest that it might be a pathogen, could be explained by differences in pathogenicity between isolates at the sub-species level. After conducting several genomic analyses aimed at identifying genetic differences between isolates from cattle with both high and low inflammation, little evidence was found to support the existence of an *A. urinaeequi* pathotype. Instead, minor differences in the genome are more likely in response to living in a low inflammation environment and may suggest that *A. uriniqeequi* is instead incidentally isolated from mammary glands infected with a different pathogen.

## Introduction

Bovine mastitis remains one of the most important health challenges in dairy production, and results in substantial economic losses through reduced milk yield, altered milk quality, treatment costs, and premature culling (Aghamohammadi et al., 2018). Somatic cell count (SCC) is a measure of the white blood cells and udder tissue cells present in milk that is widely used as a practical indicator of mammary gland (MG) inflammation and milk quality and is routinely used for herd monitoring and management decisions (Dohoo & Meek, 1982). However, elevated SCC can arise from multiple interacting factors, including host characteristics, management conditions, pathogen exposure, and the biological properties of bacteria colonizing the udder (Bobbo et al., 2021; Condas et al., 2017; Dohoo & Meek, 1982; Fry et al., 2014). Understanding how bacterial traits relate to SCC is therefore important for both mastitis control and interpretation of milk quality metrics.

*Aerococcus urinaeequi* is frequently recovered from bovine milk and MG samples; however, the ecological role that *A. urinaeequi* plays in the MG and the relevance of this species to MG health remain poorly understood. In several studies, *A. urinaeequi* has been found in milk collected from cattle with subclinical mastitis (SCM) (Alessandri et al., 2023; Vermeersch et al., 2024; Yalcin et al., 2024). However, *A. urinaeequi* has also been found in in milk samples taken from apparently healthy cattle, without clinical signs of illness (Alessandri et al., 2023; Vermeersch et al., 2024; Yalcin et al., 2024); and more recent studies have reported negative correlations between the presence of *A. urinaeequi* and clinical mastitis caused by major pathogens, including *Staphylococcus aureus* (Park et al., 2021; Park, Jung, O’Brien, et al., 2022), *Escherichia coli* (Jung et al., 2024), and *Klebsiella pneumoniae* (O’Brien et al., 2024). This contradiction may partially be explained by a prevalent misclassification of *A. urinaeequi* as *Aerococcus viridans* in the literature*. A. viridans* is an emerging aetiological agent of SCM (Kang et al., 2025; Liu et al., 2015; Sun et al., 2017; Xu et al., 2026). There is 99.9% similarity between the 16S rRNA genes of *A. urinaeequi* and *A. virdians*, which makes 16S rRNA sequence analysis unable to reliably distinguish between these two species (Felis et al., 2005); and MALDI-TOF identification has also been shown to be unreliable in differentiating these two species (W. Zhou et al., 2022; W. Q. Zhou et al., 2014). Elucidating the role of *A. urinaeequi* in bovine MG health is of interest to those who wish to further develop this species as a MG probiotic.

*Aerococcus sp.* are classified as lactic acid bacteria (LAB), and are commonly recovered from environmental and host niches, including milk, the urinary tract, and skin (Butcher et al., 2022; Sihvonen et al., 2022; Xu et al., 2026; W. Zhou et al., 2022). Compared with better-characterized species such as *A. urinae* and *A. viridans*, *A. urinaeequi* remains relatively understudied, with limited information available regarding its ecology, genomic diversity, and functional role in host environments. There are very few documented human reports of *A. urinaeequi*, and when it is recovered clinically, it is sometimes treated as a possible opportunistic pathogen (Tai et al., 2021; W. Zhou et al., 2016). This cautious approach is partly because the genus contains known human pathogens and partly because species-level identification has historically been difficult (Narayanasamy et al., 2017; Rasmussen, 2016; W. Zhou et al., 2022).

The nature of host-bacterial interactions can vary greatly even between isolates of the same species. Some lineages of the same species have different roles as a commensal, a potentially fatal pathogen, or a symbiont that can effectively shield the host from incoming pathogens. The differences in pathogenic or probiotic potential of the same bacterial species are largely governed by differences in the composition of the accessory genome. For example, if *E. coli* carries and expresses stx*1*, s*tx2*, or both, inside a permissive host, such as humans, the symptoms of an infection can be diarrhea, bloody diarrhea, hemolytic uremic syndrome (HUS), and serious post-acute sequelae (Karmali et al., 1983). But without the *stx* or any of the other many virulence factors known to be part of the *E. coli* pangenome, *E. coli* resides innocuously in the gut of most humans (Foster-Nyarko & Pallen, 2022). Some *E. coli* strains such as *E. coli* Nissle are beneficial to the human gut and provide significant beneficial effects during colonization by pathogenic *E. coli* (Pradhan & Weiss, 2020). Although, the mechanisms of these beneficial effects and the genes responsible for them are far less understood relative to virulence genes.

In this study, we hypothesized that differences in the accessory genome of *A. urinaeequi* were responsible for the conflicting reports in the literature regarding the pathogenic, commensal or symbiotic role that this organism plays in the bovine MG. We performed a comparative genomic analysis of *A. urinaeequi* isolates obtained from dairy milk with low (< 25,000 cells/mL), medium (25,000 ≤ SCC ≤ 200,000 cells/mL), and high (> 200,000 cells/mL) SCC levels. The objective was to characterize genomic diversity within this species, identify candidate virulence markers that differed were enriched in high SCC samples, and describe the distribution of genomic features across the isolate collection. Ultimately, our goal is to identify genetic markers for pathogenic or symbiotic potential in *A. urinaeequi* lineages.

## Materials and Methods

### Sample Collection, Classification, and Sequencing

Seventy *A. urinaeequi* isolates were obtained from the Mastitis Pathogen Culture Collection at the Faculté de médecine vétérinaire in Saint Hyacinthe, Québec. The isolates, along with their samples and metadata, were originally collected as part of the National Cohort of Dairy Farms study of the Canadian Bovine Mastitis Research Network (Reyher et al., 2011). One additional strain was isolated from the McGill Macdonald Campus Farm. The isolates used in this study originated from dairy farms in Alberta, Québec, and Atlantic Canada (Table S1). Isolates were classified into three groups based on the SCC of the milk from which they were isolated: SCC_low_ < 25,000 cells/mL (42 isolates), SCC_medium_ 25,000 ≤ SCC ≤ 200,000 cells/mL (15 isolates), and SCC_high_ > 200,000 cells/mL (14 isolates). Isolates were received from the Canadian Bovine Mastitis and Milk Quality Research Network as lyophilized cultures. The lyophilized isolates were reactivated on Tryptic Soy Agar (TSA; VWR, USA) at 37 °C overnight or until visible colonies appeared. The recovered isolates were stored at −80 °C using the Microbank™ Bacterial and Fungal Preservation System (Fisher Scientific, USA). Before genomic DNA extraction, isolates were recovered from the −80 °C stocks on TSA and incubated overnight at 37 °C. A single colony was then inoculated into Tryptic Soy Broth (TSB; VWR, USA) and incubated overnight at 37 °C with shaking at 200 rpm. Genomic DNA was extracted from the resulting overnight liquid culture using the DNeasy UltraClean Microbial Kit (Qiagen, Germany) according to the manufacturer’s instructions. Libraries were prepared using the Nextera DNA Flex Kit (Illumina, USA), and sequencing was performed on an Illumina MiSeq platform to generate 2 × 300 bp paired-end reads.

The genome analysis workflow used in this study followed the biomARkers pipeline (Rich et al. 2026), with minor modifications to suit the present dataset (https://github.com/Kayleerich/biomARkers). Raw paired-end reads were initially evaluated using FastQC v0.12.1 (http://www.bioinformatics.babraham.ac.uk/projects/fastqc/), followed by adapter removal and quality trimming with fastp v1.0.1 (Chen et al., 2018). *De novo* genome assemblies were generated from trimmed reads using Unicycler v0.5.1 (Wick et al., 2017), which employs SPAdes v4.0.0 (Bankevich et al., 2012) for short-read assembly. Assembly quality was assessed using QUAST v5.2.0 (Gurevich et al., 2013), and genome completeness was evaluated with BUSCO v5.2.2 (Manni et al., 2021) in genome mode against the lactobacillales_odb10 lineage dataset; contigs shorter than 500 bp were removed using seqkit v2.5.1. Final genome annotation was performed using Bakta v1.11.4 locally with a full database and the parameters --genus Aerococcus --species urinaeequi --gram + to predict protein-coding genes, rRNAs, and tRNAs (Schwengers et al., 2021).

### Pan Genome Partitioning and Phylogenetic Analysis

Annotated protein sequences generated by Bakta were used as input for comparative genomic analyses. Orthogroups (OGs) were inferred from the proteomes using OrthoFinder v3.1.2 (Emms & Kelly, 2015, 2019). OG prevalence was calculated in R v4.5.2 as the proportion of isolates in which each OG was detected. The core genome comprised hard-core clusters present in at least 99% of isolates and soft-core clusters present in at least 95% but fewer than 99% of isolates. The accessory genome comprised shell clusters present in at least 15% but fewer than 95% of isolates and cloud clusters present in fewer than 15% of isolates.

Protein sequences were clustered using CD-HIT v4.8.1 with a sequence identity threshold of 90% and a length-difference cutoff of 0.80, requiring the shorter sequence to be at least 80% of the length of the cluster representative (W. Li & Godzik, 2006; Wei et al., 2023). Representative sequences from the core clusters were used to construct a custom amino acid database for phylogenetic reconstruction with PhyloPhlAn v3.1.68 (Segata et al., 2013). Predicted proteomes in FAA format were then analyzed with a custom PhyloPhlAn workflow incorporating DIAMOND v2.1.22 (Buchfink et al., 2015) for database search and mapping, MAFFT for multiple sequence alignment, trimAl for alignment trimming, FastTree for preliminary tree inference, and RAxML for final tree reconstruction. Analyses were performed in amino acid mode under the low diversity setting, with greedy trimming, a not variant threshold of 0.99, removal of fragmentary entries, a fragmentary threshold of 0.67, and a minimum marker entry threshold corresponding to 65% of retained marker families. The resulting phylogeny was used to assess genomic relatedness among isolates and was visualized in R using ggtree v4.0.4.

### Detection of ARGs and Other Accessory Functional Features

ARGs were identified using the Resistance Gene Identifier (RGI) v6.0.4, in conjunction with the locally installed Comprehensive Antibiotic Resistance Database (CARD; v4.0.1) (Alcock et al., 2020). For each isolate, FAA files were screened with rgi main in protein mode against the local CARD database. Only Perfect and Strict hits were retained as high-confidence ARG calls.

VFs, bacteriocins, and lantibiotics were screened by similarity searching of predicted protein sequences using DIAMOND v2.1.22. FAA files from each isolate were searched with diamond blastp against locally formatted reference protein databases. The VF reference set was downloaded from the VRprofile resource (J. Li et al., 2018) (accessed on 16 Feb 2026), whereas bacteriocin and lantibiotic reference datasets were obtained from BAGEL4 (van Heel et al., 2018) (accessed on 16 Feb 2026). Searches were conducted with the --very-sensitive setting, and hits were retained only when they satisfied thresholds of at least 75% amino acid identity, at least 70% query coverage, and an E value of 1 × 10⁻¹⁰ or lower. Only the top-scoring hit per query was retained using --max-target-seqs 1. Secretion systems were screened using MacSyFinder v2.1.6 with the TXSScan v1.1.4 model package using the default settings.

### Identification and Characterization of Mobile Genetic Elements

Prophage regions were identified from assembled genomes using PHASTEST v3.0, deployed locally through the official Docker distribution built on 5 February 2026 (Wishart et al., 2023). Genome assemblies in FASTA format were analyzed in contig mode using the deep search setting. Downstream analyses focused on prophage regions classified as Intact. Coordinates of Intact regions were obtained from PHASTEST output and mapped to the corresponding assembly contigs, and intact prophage nucleotide sequences were extracted from the original assemblies using the faidx function in SAMtools v1.22.1 (H. Li et al., 2009). To assess relatedness among intact prophages, extracted nucleotide sequences were compared using Mash v2.3 (Ondov et al., 2016). Prophage sequences were converted into MinHash sketches using Mash v2.3, and pairwise Mash distances were calculated from the sketches using mash triangle, generating a lower-triangular distance matrix. Pairwise prophage distances were imported into R and used to infer a prophage phylogram with the Neighbour-Joining algorithm implemented in the ape v5.8.1 package. Gene content comparisons of representative prophage regions were further examined using clinker v0.0.32 (Gilchrist & Chooi, 2021).

Plasmid content was characterized from assembled genomes using MOB-suite v3.1.9 (Robertson & Nash, 2018). Draft assemblies were processed with mob_recon to identify and extract putative plasmid sequences and to annotate features involved in plasmid mobility using a locally initialized MOB-suite database. The resulting plasmid FASTA sequences were then analyzed with mob_typer to infer plasmid mobility profiles and to identify markers for replicon types and mobilization components, including relaxase or MOB class, mating pair formation, and oriT when detected. Plasmid sequences were further grouped into primary and secondary clusters based on sequence similarity and reference relationships, and cluster summaries were generated from the MOBtyper cluster summary output. High confidence was defined as plasmid sequences assembled as a single contig with at least one Bakta predicted coding sequence.

To support functional interpretation, all putative prophage and plasmid sequences were annotated with Bakta v1.11.4.

### Identification of OGs That Distinguish SCC Categories Using Machine Learning

OG analyses were performed following the biomARkers workflow with minor modifications to account for the three-class analysis required in this study (Rich et al., 2026). Briefly, OGs present in fewer than 5% or more than 95% of isolates were excluded. OGs with identical presence–absence patterns across isolates were collapsed to a single representative feature to reduce redundancy. The filtered dataset was split into training and testing subsets using an 80:20 ratio. Random Forest (RF) classification was implemented in Python using RandomForestClassifier from scikit-learn v1.8.0. Different random seeds for data splitting and model training were tested to identify models with improved accuracy, macro-averaged F1 score, and macro-averaged precision. Isolates were then partitioned into two RF clusters using the FGClustering module, and these clusters were used to prioritize candidate markers for the target of interest. The SCC_low_ group was specified as the target of interest. OGs enriched within each cluster were ranked using local feature-importance measures, and frequent pattern growth and association rule learning were applied to identify co-occurring marker combinations. Candidate biomarker groups were subsequently filtered based on statistical significance and association thresholds, with the maximum number of OGs per biomarker group limited to four.

Elastic net regularized multinomial logistic regression was applied as a complementary supervised learning approach to the same OG presence–absence matrix. Analyses were performed in Python using an 80:20 train-test split, outer 5-fold cross-validation repeated 20 times, and inner 5-fold cross-validation for regularization tuning. The model was implemented using LogisticRegressionCV with the saga solver, elastic net penalty, balanced class weights, and negative log-loss for model selection. Candidate regularization was evaluated across 20 values of C and a range of l1_ratio values from 0.05 to 0.95. Features were standardized within a pipeline using StandardScaler. Model performance across outer cross-validation folds was summarized using balanced accuracy, macro F1, and one-vs-rest macro-AUC where applicable. Marker stability was assessed by recording how often each OG received a non-zero coefficient across repeated outer cross-validation fits, both across any class and specifically for the target of interest. SCC_low_ was defined as the target of interest, and SCC_low_ markers were further summarized according to the mean coefficient sign to indicate enrichment or depletion in the target class.

## Results

### Pangenome

After genome assembly, we assessed assembly completeness using BUSCO and found an average completeness score of 97.0% (96.5%-97.3%) across the 71 isolates (Supplementary Table 1). From the Bakta annotations, we identified an average of 1851 (1786 to 2011) coding sequences (CDSs), 52 tRNA genes, and 4 rRNA genes per isolate. We identified 2,877 protein-coding OGs in the pangenome of the 71 *A. urinaeequi* isolates (Table S2). Of these, 1,477 (51.3%) were assigned to the core genome, defined as present in at least 95% of isolates, whereas 1,400 (48.7%) belonged to the accessory genome, defined as present in fewer than 95% of isolates (Figure 1A). Within the core genome, we found 1,395 (48.5%) OGs that were present in at least 99% of isolates and were therefore classified as the hard-core genome, while 82 (2.9%) OGs were present in 95-99% of isolates and were classified as the soft-core genome. We further divided the accessory genome into the shell genome, comprised of 582 (20.2%) OGs present in 15 to 95% of isolates, and the cloud genome, comprised of 818 (28.4%) OGs present in fewer than 15% of isolates. Among the cloud OGs, five (0.2%) were unique to a single isolate. When we added genomes one at a time, the number of core OGs decreased until additional genomes had little further effect, whereas the total number of OGs in the pangenome continued to increase with each added genome (Figure 1B). Fitting the mean pangenome accumulation curve to Heap’s law was consistent with an open pangenome (α=0.104).

**Figure 1.**
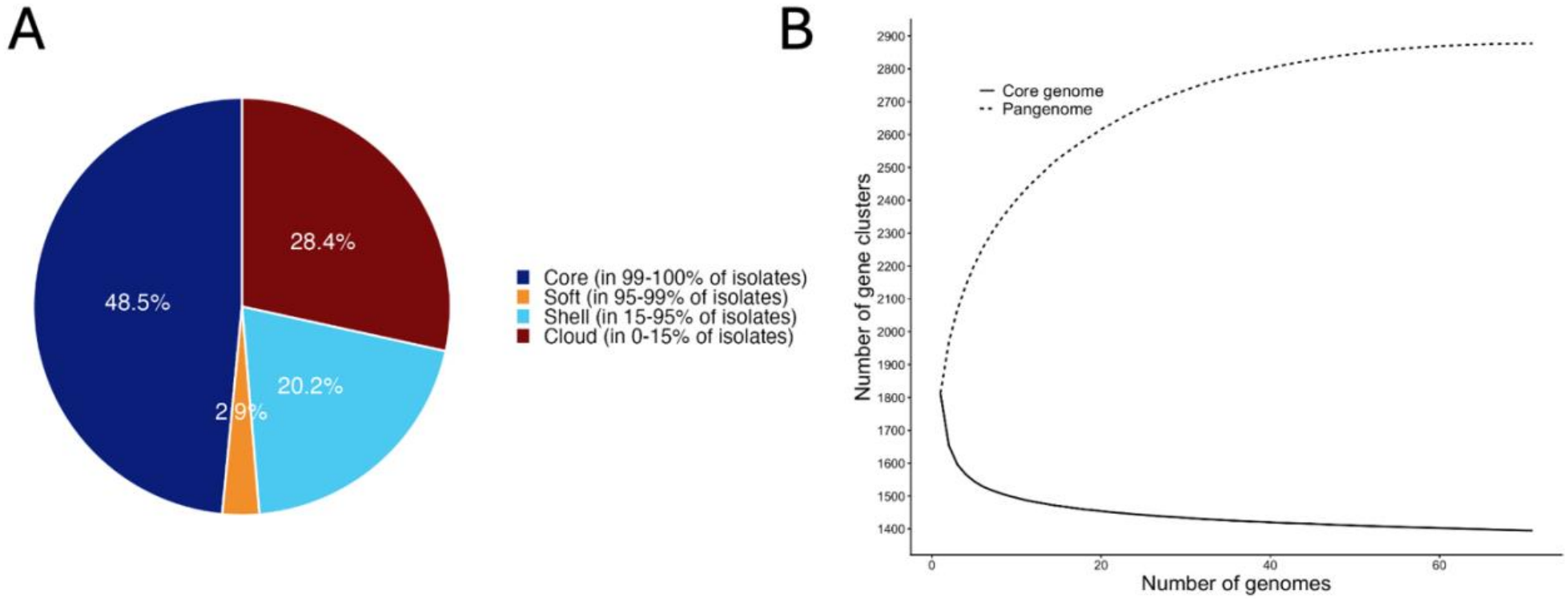
Pangenome analysis of 71 *A. urinaeequi* isolates. (A) Pie chart showing the proportions of hard core (dark blue), soft core (orange), shell (light blue), and cloud OGs (red) identified from the 2,877 OGs in the pangenome. (B) Rarefaction curve showing changes in the number of shared and total OGs, respectively, as genomes were sequentially added. The core genome stabilized at approximately 1,400 OGs, while the pangenome approached 2,900 OGs.

### Phylogenetic Relationships and Accessory Genome Structure

To examine genomic relationships among the 71 *A. urinaeequi* isolates, we compared the core genome phylogeny with OG presence and absence patterns across the dataset (Figure 2). The core genome tree resolved multiple clades (Figure 2A). One clade, designated Group A, was composed of 15 isolates, including 12 SCC_low_, 3 SCC_medium_, andno SCC_high_ isolates. Accessory genome clustering showed partial concordance with the core genome phylogeny, with closely related isolates often sharing similar accessory gene profiles (Figure 2). In contrast, counts of VFs, ARGs, prophages, and plasmids varied across the phylogeny and were observed in multiple clades (Figure 2A).

**Figure 2.**
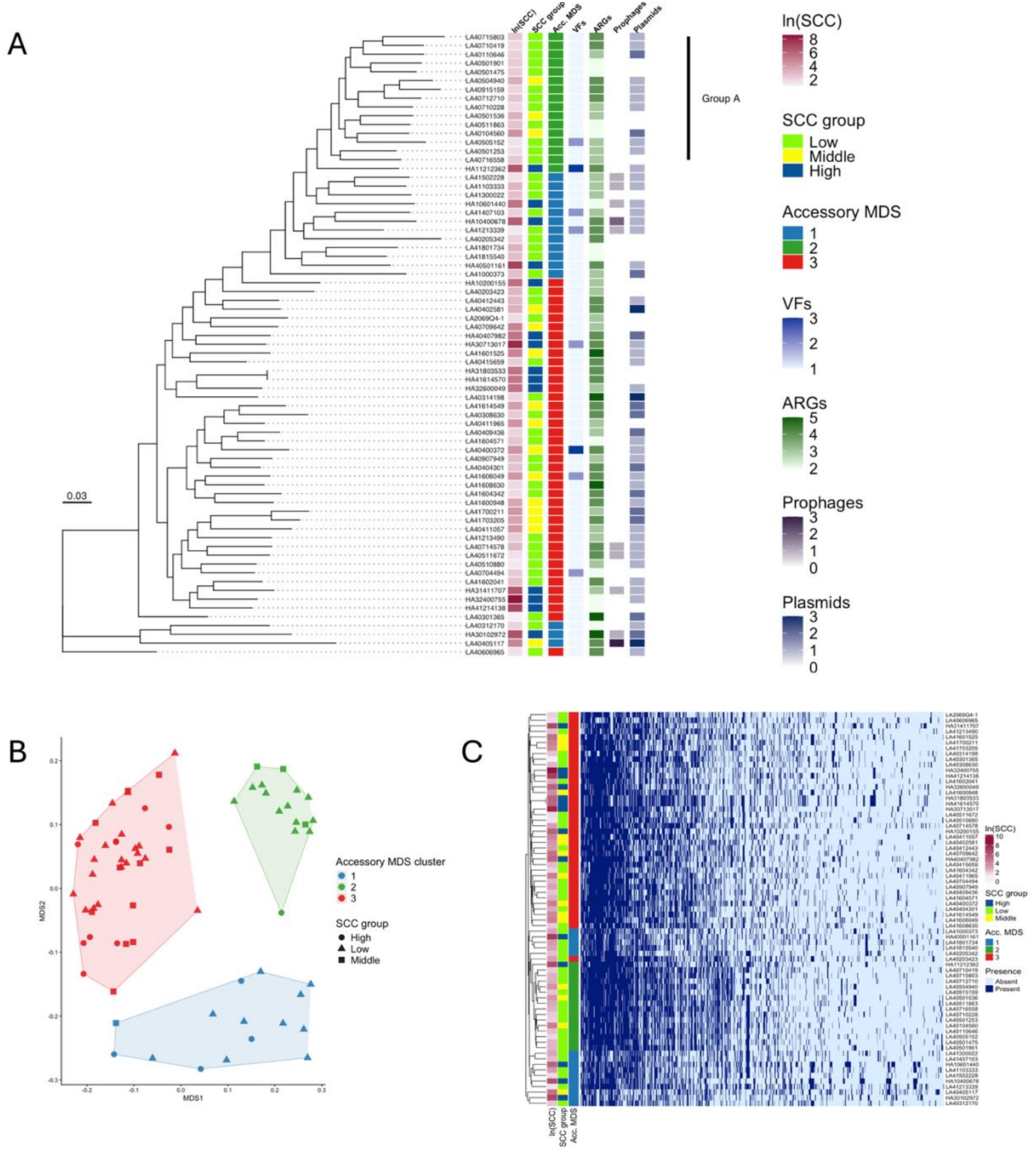
Core genome phylogeny and accessory genome variation among 71 *A. urinaeequi* isolates. (A) Core genome phylogeny annotated with ln(SCC), SCC group, accessory genome cluster assignment derived from the MDS analysis in panel B, and counts of VFs, ARGs, prophages, and plasmids for each isolate. (B) Multidimensional scaling (MDS) ordination based on accessory OG presence-absence profiles, showing three accessory genome clusters. Points are coloured by accessory genome cluster and shaped by SCC group, and polygons outline the distribution of isolates within each cluster. (C) Heatmap of accessory OG presence and absence across isolates, with rows representing isolates and columns representing OGs. Isolates are ordered by hierarchical clustering of accessory genome profiles, and side annotations indicate ln(SCC), SCC group, and accessory genome cluster assignment derived from the MDS analysis in panel B. Dark blue indicates OG presence and light blue indicates absence.

We examined accessory genome variation using ordination of OG presence and absence profiles. The isolates formed three major clusters in multidimensional scaling (MDS) space (Figure 2B). Notably, Cluster 2 contained only one SCC_high_ isolate, whereas the remaining isolates in this cluster belonged to the SCC_low_ or SCC_medium_ groups. These SCC_low_ and SCC_medium_ isolates corresponded to Group A in the core genome phylogeny (Figure 2A). Hierarchical clustering of accessory OG presence and absence profiles showed partial agreement with the MDS clustering (Figure 2C). Isolates assigned to accessory genome Cluster 2 formed a coherent group in the heatmap, whereas Clusters 1 and 3 appeared more dispersed. Seeing that Group A contained only SCC_low_ and SCC_middle_ isolates, we compared OG profiles between Group A isolates and all remaining isolates to identify accessory OGs that differed between Group A and the rest of the collection. Group A showed a distinct accessory genome profile, with 135 OGs enriched and 49 OGs depleted compared with non-Group A isolates (Table S3). The most strongly enriched OGs in Group A included major facilitator superfamily transporter, helix-turn-helix AraC/XylS-type domain-containing proteins, oxidoreductase, sugar phosphate isomerase, dehydrogenase, NorM/MATE-family transporter (*norM*), uronate isomerase (*uxaC*), haloacid dehalogenase-like hydrolase protein, D-mannonate oxidoreductase, 6-phosphofructokinase (*pfkB*), mannonate dehydratase (*uxuA*), and 6-phosphogluconate dehydrogenase (*gnd*). In contrast, non-Group A isolates more commonly carried OGs including 3-oxoacyl-acyl carrier protein reductase, methionyl-tRNA synthetase, gluconate transporter (*gntP*), ATP-dependent phosphoenolpyruvate carboxykinase, ATP-binding cassette transporter ATP-binding proteins, phosphotransferase system sugar, fructose, and glucitol transporter subunits, acyl-coenzyme A dehydrogenase, and electron transfer flavoprotein subunits (Table S3; Figure S1).

The ARG profile was characterized by the conservation of *vanT* and *vanY* across all the isolates, whereas we found that *InuA*, *ANT(9)-Ia*, *InuG*, *tet(M)*, *catA8*, *dfrG*, and *APH(2’’)-IIIa* were only present in subsets of strains (Figure 3). Among the VFs, we found *clpP* in all isolates, while the occurrence of *hasC*, *wbtF*, *cap8E*, *cps4I*, and *katA* was limited and variable. We also found that putative bacteriocin BAGEL4 hits were uncommon overall, with only sporadic detection of annotations corresponding to BhtB and Circularin_A. However, we did not detect clear grouping by SCC category based on hierarchical clustering of these features.

**Figure 3.**
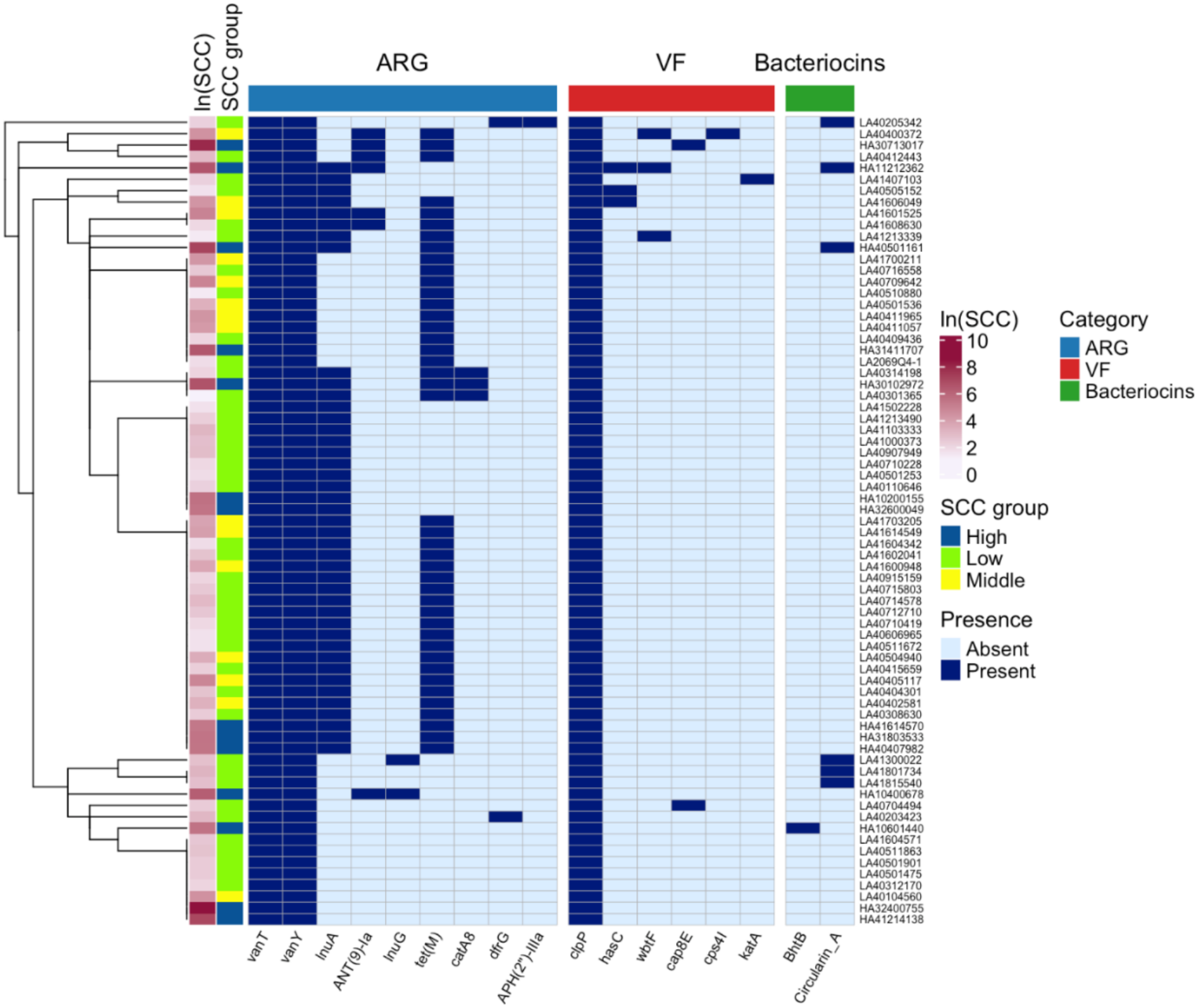
Hierarchical clustering heatmap of ARGs, VFs, and bacteriocin genes across the isolates. Each row corresponds to one isolate and each column to one gene, with genes grouped by category. The side annotations indicate ln(SCC) and SCC group. ARG and VF profiles were dominated by a core set of commonly present genes, while putative bacteriocin biosynthesis genes were less frequent and more variable among isolates. No strong overall separation by SCC group was apparent, although some local clustering patterns were observed.

### Distribution of Plasmids and Prophages Across the Isolates

Prophages were uncommon among our collection, with only 10 isolates carrying detectable intact prophage (Figure 2A). Among prophage-positive isolates, the number of prophages per genome ranged from 1 to 3. We also found that prophage-positive isolates occurred in a limited number of clades which were not evenly distributed across the phylogeny (Figure 2A). Across these 10 isolates, we identified 13 intact prophage regions. These prophages ranged from 34.1 to 53.8 kb in length and encoded 43 to 65 predicted proteins, including 27 to 43 proteins annotated with phage functions (Table S4). All prophages contained hallmark genes associated with integration and phage particle assembly, most commonly integrase, terminase, portal, capsid, and tail genes. The closest phage matches were diverse, with top hits to phages of *Listeria*, *Streptococcus*, *Enterococcus*, *Lactobacillus*, *Bacillus*, and *Lactococcus* (Supplementary Table 4). To further examine relatedness among these elements, intact prophage sequences were compared using Mash distances and visualized as a Neighbour Joining tree (Figure 4A). This analysis resolved small groups of more closely related prophages, while other prophage sequences were more distinct and separated by longer branch lengths. Comparison of representative prophages also showed that subsets of prophages shared conserved blocks of homologous genes, yet substantial variation in gene content and gene organization was evident across the dataset (Figure 4B). No ARG or VF genes were detected within the intact prophage regions.

**Figure 4.**
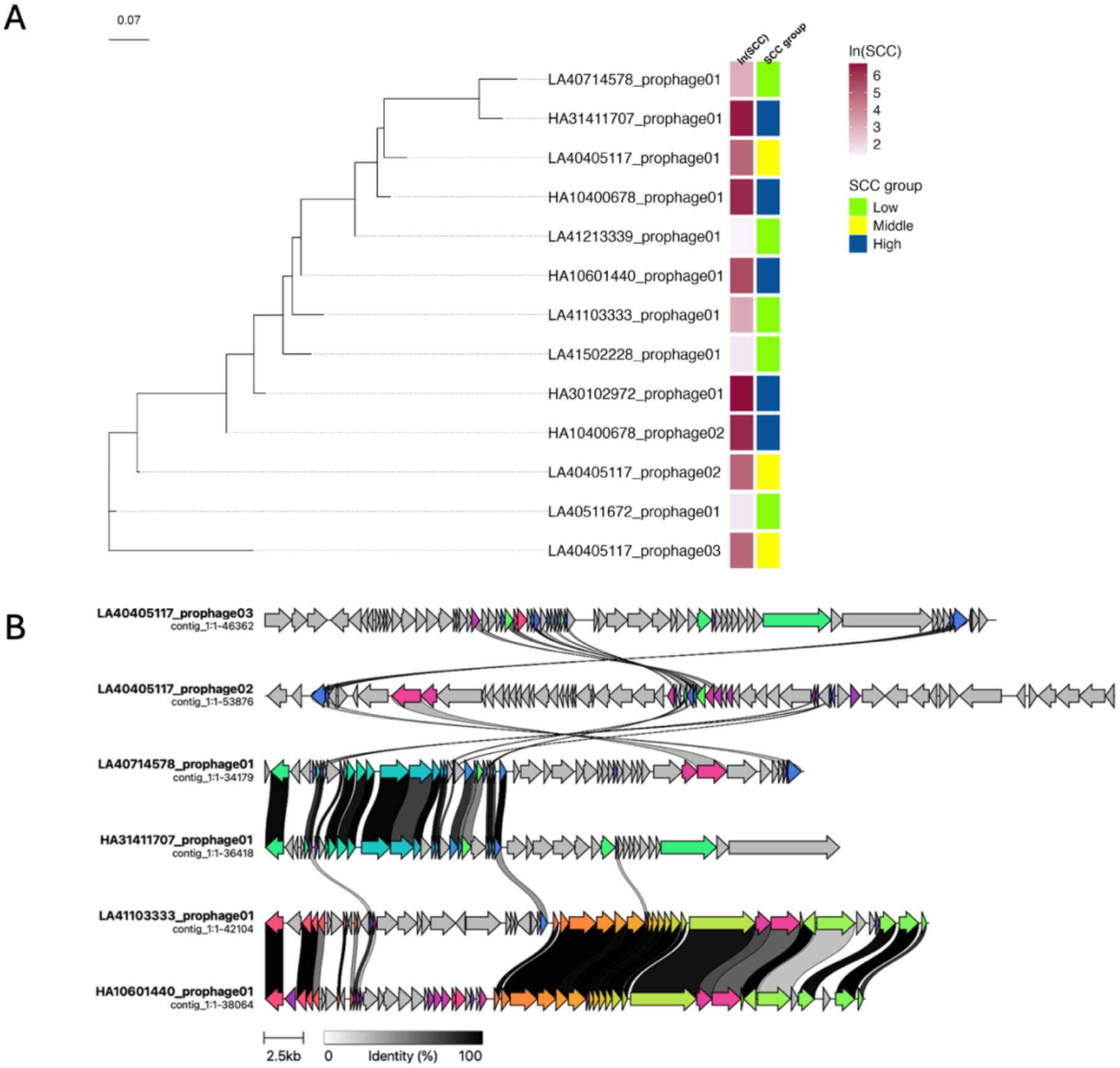
Pairwise distance phylogeny and comparative gene organization of representative intact prophages. (A) Neighbour-Joining phylogram of intact prophage sequences inferred from Mash pairwise distances. Host isolate ln(SCC) values and SCC groups are shown as annotations. (B) Comparative visualization of representative prophage regions generated using clinker. Predicted open reading frames are shown as arrows, and shaded connectors indicate homologous sequence blocks between prophages, with darker shading indicating higher sequence identity.

Our comparative analysis of putative plasmid clusters identified four major MOB-suite primary clusters, designated AB630, AE387, AA010, and AD097, which differed markedly in abundance and annotation features (Table S5; Table 1; Figure 5). We found that plasmid carriage varied across the isolate collection, with most isolates harbouring at least one plasmid and some carrying up to three (Figure 2A). In total, we identified 73 putative plasmid sequences, of which AB630 was the dominant cluster (n = 45), followed by AE387 (n = 14), while AA010 and AD097 were each comprised of 7 plasmids. Cluster AB630 was the most widely distributed plasmid cluster, whereas the remaining clusters were detected in fewer isolates (Figure 5).

**Table 1.**
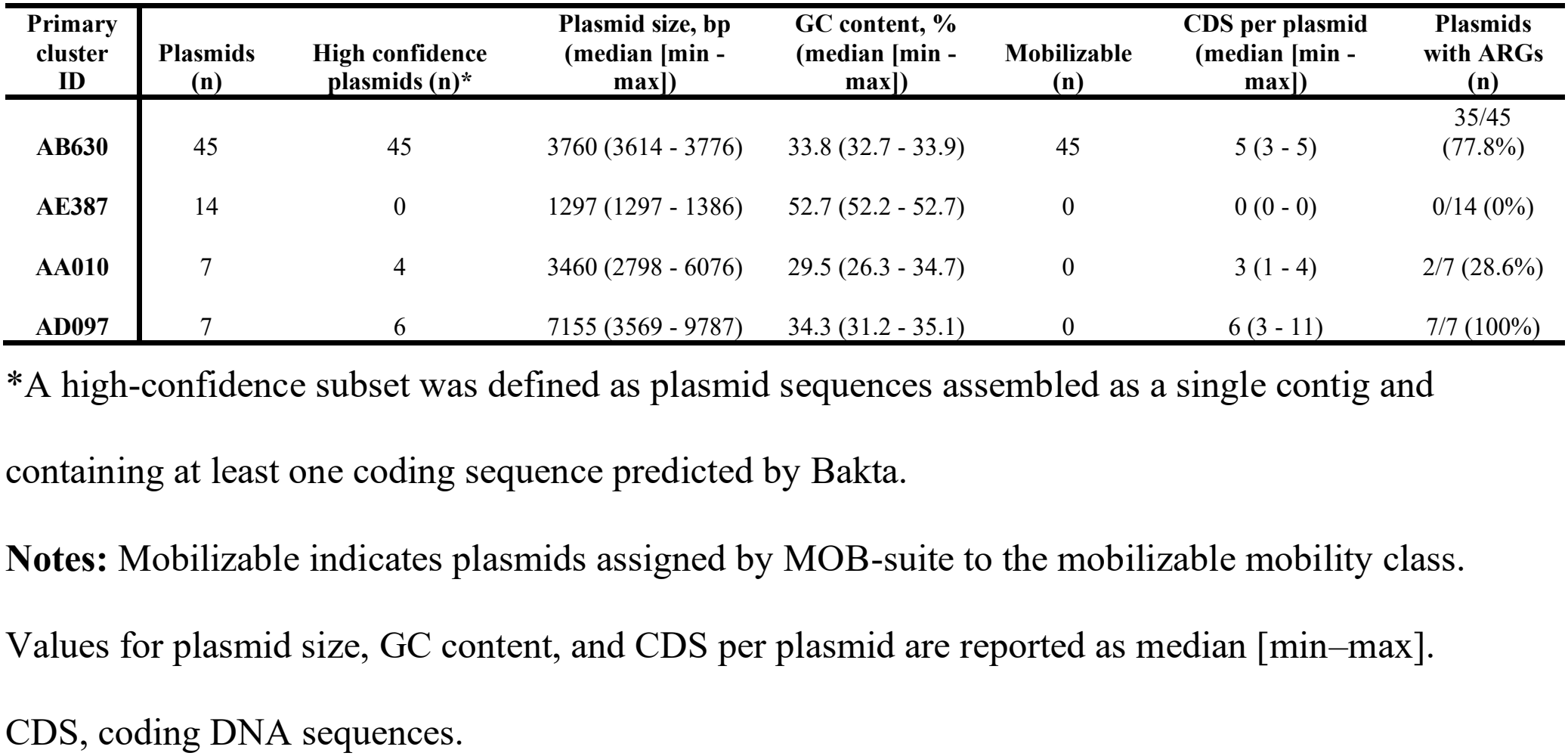
Summary characteristics of plasmid clusters identified in the isolate collection.

**Figure 5.**
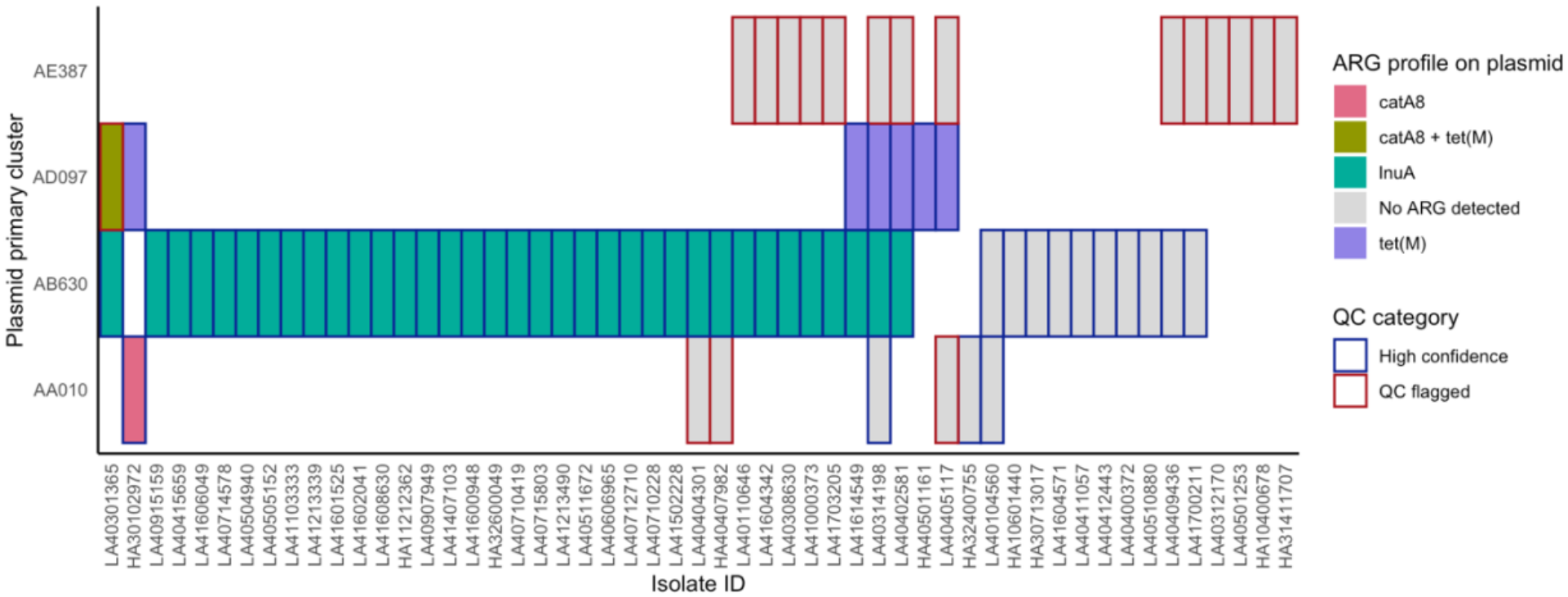
Distribution of plasmid clusters and ARG profiles. Each column represents an isolate, and each tile indicates the detection of a plasmid assigned to one of the four primary plasmid clusters identified by MOB-suite. Rows correspond to primary plasmid clusters (AB630, AD097, AA010, and AE387). Tile fill colour indicates the ARG profile detected on the plasmid, including *catA8*, *tet(M)*, *lnuA*, *catA8* + *tet(M)*, or no ARG detected. Tile border colour indicates plasmid quality category, with blue outlines representing high confidence plasmids and red outlines representing QC-flagged plasmids.

Cluster AB630 represented the predominant plasmid type in our dataset and was composed entirely of high-confidence, single-contig, mobilizable plasmids. These plasmids were highly uniform in size (3,614 to 3,776 bp) and GC content (approximately 32.7 to 33.9%), typically carried MOBV relaxases, and were consistently assigned to the Bacilli host range. Nearly all AB630 plasmids matched *Lactobacillus curvatus* as the nearest reference sequence, with one plasmid instead matching *Lactobacillus sakei* (Table S5). We also found that AB630 most frequently carried *lnuA*, making it the main plasmid cluster carrying this lincosamide resistance gene in our dataset. Cluster AE387 was the second most prevalent plasmid type and consisted entirely of non-mobilizable, single-contig plasmids with no predicted coding sequences. These sequences were small (1,297 to 1,386 bp), had relatively high GC content (52.2 to 52.7%), and all matched *S. aureus* as the nearest reference.

We found greater heterogeneity in size and annotated features among the less abundant clusters, AA010 and AD097. Cluster AA010 was comprised of non-mobilizable plasmids ranging from 2,798 to 6,076 bp, with both high-confidence single-contig plasmids and lower-confidence multi-contig plasmids represented in the cluster. Most AA010 plasmids carried replicon annotations, and their predicted and observed host ranges spanned Bacillota, Bacteroidota, and Pseudomonadota, with nearest reference sequences previously identified in *S. aureus*. Cluster AD097 was also non-mobilizable and varied in size from 3,569 to 9,787 bp. It contained mostly high-confidence single-contig plasmids, along with one lower-confidence multi-contig plasmid. These plasmids matched *E. coli* reference sequences and were assigned to two nearest reference accessions. We also found differences in ARG content between these less frequent plasmid groups. *catA8* was detected on one AA010 plasmid, whereas all AD097 plasmids carried *tet(M)*, either alone or together with *catA8*.

### Machine learning identifies OGs that differentiate SCC groups

To identify candidate OGs that varied among SCC categories, we applied both Random Forest (RF) and elastic net logistic regression.

From the RF workflow, we identified 54 OGs of interest (Table S6; Figure 6A), which were more prevalent in SCC_low_ than in SCC_high_ isolates. We then examined whether these OGs corresponded to the overall isolate structure identified from the RF analysis by clustering isolates with the FGClustering module. The analysis partitioned the isolates into two RF groups, referred to here as RF_low_ and RF_high_. These names reflect their SCC composition, with RF_low_ enriched for SCC_low_ isolates and RF_high_ enriched for non-low-SCC isolates. The RF_low_ cluster contained 46 isolates, including 36 SCC_low_, 7 SCC_medium_, and 3 SCC_high_ isolates, whereas the RF_high_ cluster contained 25 isolates, including 6 SCC_low_, 8 SCC_medium_, and 9 SCC_high_ isolates. These OGs showed two distinct prevalence patterns. A subset was more prevalent in SCC_low_ isolates and in the RF_low_ cluster. For example, OG0001737 (RDD family protein) was detected in 66.7% of SCC_low_ isolates but was absent from SCC_high_ isolates and was substantially more prevalent in RF_low_ than in RF_high_ (71.7% vs. 8.0% of isolates). Similar trends were observed in other OGs such as OG0001640 (6-phospho-beta-glucosidase), OG0001760 (DUF2316 domain-containing protein), OG0001809 (*uxuA*), and OG0001792 (Bifunctional 4-hydroxy-2-oxoglutarate aldolase/2-dehydro-3-deoxy-phosphogluconate aldolase). In contrast, another subset of OGs showed the opposite pattern, being more prevalent in SCC_high_ isolates and in the RF_high_ cluster than in SCC_low_ isolates and the RF_low_ cluster. These included OG0001629 (*padR*), OG0001631 (*gntP*), OG0001638 (3-oxoacyl-ACP reductase), and OG0001692/OG0001693 (ABC transporter ATP-binding proteins), which were more prevalent in SCC_high_ and RF_high_ than in SCC_low_ and RF_low_.

**Figure 6.**
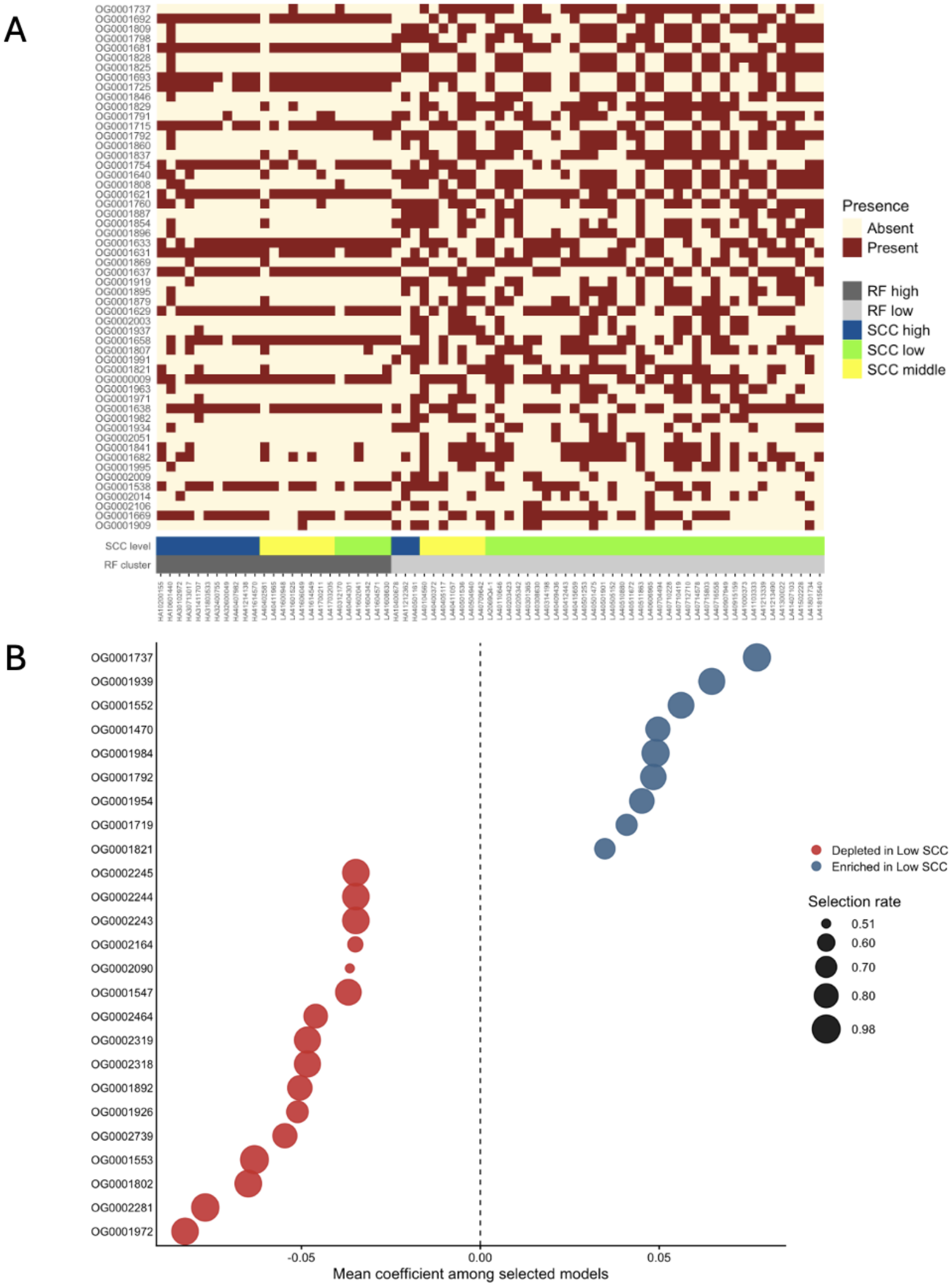
Machine learning identifies OGs that distinguish SCC categories. (A) Heatmap of OG presence and absence for candidate markers identified by the RF analysis in *A. urinaeequi*. The OGs shown are those retained by the RF biomarker workflow as significant features in the RF cluster of interest at p < 0.01, after exclusion of OGs also identified in the non-target set. Rows correspond to OG IDs and columns to isolates. Presence is shown in dark red and absence in light beige. Annotation bars indicate SCC level and RF cluster assignment, with SCC_high_ in dark blue, SCC_low_ in green, SCC_middle_ in yellow, RF_high_ in dark grey, and RF_low_ in light grey. (B) Elastic net coefficient stability plot for OGs associated with SCC_low_. Each point represents one OG, positioned by its mean coefficient among selected models, with point size proportional to selection rate (Table S7). OGs with positive coefficients are enriched in SCC_low_ and are shown in blue, whereas OGs with negative coefficients are depleted in SCC_low_ and are shown in red.

Using elastic net logistic regression, we identified 25 candidate OGs that contributed to distinguishing SCC_low_ isolates from the other SCC categories (Table S7; Figure 6B). We interpreted OGs with positive coefficients as enriched in SCC_low_, whereas those with negative coefficients as depleted in SCC_low_. The strongest positively associated OGs included OG0001737 (RDD family protein; 66.7% in SCC_low_ versus 0% in SCC_high_), OG0001792 (bifunctional 4 hydroxy 2 oxoglutarate aldolase/2 dehydro 3 deoxy phosphogluconate aldolase; 59.5% versus 21.4%), and OG0001939 (cation transport ATPase; 35.7% versus 14.3%). OGs that were depleted in SCC_low_ isolates included OG0001972 (*tnp*), OG0001802 (*istA*), OG0001553 (*lacB*), OG0001926 (*trxA*), and the pilus coding genes including OG0002243, OG0002244, and OG0002245.

The two machine learning approaches identified three overlapping candidate OGs enriched in SCC_low_ isolates, including OG0001737, OG0001792, and OG0001821. The coefficient directions from the elastic net analysis were overall consistent with the RF clustering patterns. Of the 25 OGs identified by elastic net, 20 showed the expected prevalence pattern. OGs enriched in SCC_low_ were generally more prevalent in RF_low_, whereas those depleted in SCC_low_ were generally more prevalent in RF_high_.

## Discussion

As pathogens colonize the MG, they stimulate inflammatory signalling, leading to the recruitment of neutrophils and other immune cells into the mammary tissue and milk (Dohoo & Meek, 1982; Rainard et al., 2022). This shift not only elevates SCCs but also corresponds with alterations in the composition and stability of the microbiome, including reduced microbial diversity and the overrepresentation of opportunistic or pathogenic taxa (Bhatt et al., 2012; Jung et al., 2024; Park, Jung, Altshuler, et al., 2022; Rainard et al., 2022; Rainard & Foucras, 2018). Consequently, SCC is widely regarded as a reliable indicator of mastitis (Bhatt et al., 2012; Jung et al., 2024; Park, Jung, Altshuler, et al., 2022; Rainard et al., 2022; Rainard & Foucras, 2018). Commensal members of the udder microbiome may contribute to host defence by via competitive exclusion by limiting pathogen establishment. *A. urinaeequi* has been detected in milk samples from apparently healthy cattle, and cattle with elevated SCC and other clinical signs of SCM. The presence of *A. urinaeequi* has shown inverse relationships with clinical mastitis caused by major pathogens, including *S. aureus*, *E. coli*, and *K. pneumoniae* (Jung et al., 2024; O’Brien et al., 2024; Park, Jung, Altshuler, et al., 2022). Beyond mastitis, *A. urinaeequi* has been shown to have a protective effect against udder cleft dermatitis lesions (Vermeersch et al., 2024), and also showed antagonistic activity to *Salmonella* colonisation in dairy products (Besnard et al., 2021). Thus, it is important to determine if *A. urinaeequi* has pathogenic potential in cattle, since recent findings indicate it may be useful as dairy probiotic. We used comparative genomics and machine learning to examine whether *A. urinaeequi* isolates from different SCC backgrounds carried distinct genomic features. We refer to these features as candidate markers, as their functional relevance requires further validation.

Across our isolate collection, we found that the few VFs that were detected encoded functions involved in general stress response or polysaccharide metabolism, rather than a repertoire of canonical virulence determinants that are clearly associated with pathogenicity. This differs significantly from the results of a similar analysis recently carried out on *A. viridans* isolates, in which isolates taken from milk samples from high SCC cattle were enriched in genes encoding for immune modulation, cellular invasion, and adherence when compared to reference strains of *A. viridans* (Xu et al., 2026). In addition, none of the putative VFs found in *A. urinaeequi* were exclusively associated with SCC_high_ milk samples, all were found in either SCC_medium_ or SCC_low_ as well. For example, one VF detected across the isolate collection was *clpP*, which encodes ClpP, the caseinolytic protease P proteolytic subunit of the ATP-dependent Clp protease system (Aljghami et al., 2022). ClpP contributes to protein quality control, stress adaptation, and bacterial fitness, and has also been implicated in virulence regulation in several bacterial pathogens, including *S. aureus* (Aljghami et al., 2022; Michel et al., 2006). However, *clpP* was detected in all isolates regardless of SCC group. Given the conserved role of ClpP in protein quality control, stress adaptation, and bacterial fitness, this pattern more likely reflects a conserved adaptive function than a pathogenic potential in *A. urinaeequi* (Aljghami et al., 2022). As such, based on current database annotation, these isolates do not harbour a VF gene complement that would be consistent with the existence of an *A. urinaeequi* pathogenic lineage, including those isolates recovered from milk with high SCC.

Plasmids were common in our collection. Among the plasmid clusters identified, AB630 was the dominant and most conserved cluster. Its small size, consistent cluster assignment, and predicted mobilizable status suggest that AB630 represents a stable plasmid lineage within the isolate collection. AB630 also represented the main plasmid background carrying *lnuA*, a plasmid-mediated lincosamide resistance gene that encodes a lincosamide nucleotidyltransferase (Lüthje et al., 2007). This association suggests that AB630 may contribute to the maintenance and potential dissemination of lincosamide resistance among *A. urinaeequi* isolates.

The recovery of *A. urinaeequi* from a subset of high SCC samples, despite the absence of an extensive VF gene repertoire, suggests that these strains might persist in an already inflamed or dysbiotic mammary environment instead of act as primary cause of inflammation. As SCC is a multifactorial phenotype shaped by both host and bacterial factors, differences among SCC groups were unlikely to be explained by a single genomic determinant (Bobbo et al., 2021; Condas et al., 2017; Dohoo & Meek, 1982; Fry et al., 2014; Rainard et al., 2022). We therefore used random forest and elastic net to identify multiple patterns that distinguish SCC_low_ isolates from other SCC categories. The two approaches identified partly different sets of candidate OGs, reflecting their different analytical properties. RF is well suited to detecting non-linear relationships and higher-order feature interactions (Basu et al., 2018), whereas elastic net favours more stable sparse predictors with primarily additive effects (Zou & Hastie, 2005). Nevertheless, the elastic net coefficient directions were generally consistent with the RF clustering patterns.

Across both analyses, several markers enriched in SCC_low_ isolates and the RF_low_ background were annotated as genes involved in carbohydrate utilization, substrate transport, and metabolism, and functions more directly related to carbohydrate catabolism, sugar processing, and substrate acquisition, including mannonate dehydratase (*uxuA*), gluconokinase (*gntK*), and a PfkB-family carbohydrate kinase, which contribute to carbohydrate catabolism, sugar processing, and substrate acquisition. These functions may support nutrient acquisition and metabolic adaptation within a relatively stable mammary environment (Daldal, 1984; Kuivanen et al., 2019; Passalacqua et al., 2016; Rainard et al., 2022; Reizer et al., 1991). In contrast, OGs depleted in SCC_low_ included the mobile-element genes *istA* and *repB* and the redox-regulation gene *trxA*, suggesting greater genome plasticity or stress adaptation among some non-SCC_low_ isolates. A sortase-dependent pilus locus was also detected in a small subset of non-SCC_low_ isolates. Although such pili can contribute to adhesion and host interaction in Gram-positive bacteria, the low prevalence of this locus indicates that it is unlikely to explain SCC differences across the collection (Mandlik et al., 2008).

## Conclusion

In conclusion, *A. urinaeequi* isolates from dairy samples with varying SCC levels exhibited substantial genomic and phylogenetic diversity. Although known ARGs, putative VFs, prophages, and plasmids provided important descriptive context, these features alone did not explain SCC patterns. Instead, machine learning analyses identified gene presence–absence signatures that distinguished SCC_low_ isolates, suggesting that subtle differences in accessory genome content may separate strains recovered from samples with different inflammatory profiles. These findings refine our understanding of genomic diversity within bovine *A. urinaeequi* and help to elucidate its role in mammary gland health and disease.

## Author Contributions

Zhangbin Cai – Conceptualization, Formal Analysis, Investigation, Visualization, Methodology, Writing – Original draft

Kaylee D. Rich - Conceptualization, Formal Analysis, Investigation, Visualization, Methodology, Writing – Original draft

Valérie Dagenais - Formal Analysis, Investigation, Methodology, Writing – Review and Editing

Maia Sinkins - Formal Analysis, Investigation, Methodology, Writing – Review and Editing

Ngoc Sang Nguyen - Formal Analysis, Investigation, Methodology, Writing – Review and Editing

Zhixuan Feng - Formal Analysis, Investigation, Methodology, Writing – Review and Editing

Éric Brouillette - Formal Analysis, Investigation, Methodology, Writing – Review and Editing

Simon Dufour – Funding acquisition, Conceptualisation, Supervision, Project Administration, Writing – Review and Editing

François Malouin - Funding acquisition, Conceptualisation, Supervision, Project Administration, Writing – Review and Editing

Jeroen De Buck - Funding acquisition, Conceptualisation, Supervision, Project Administration, Writing – Review and Editing

Jennifer Ronholm – Funding acquisition, Conceptualisation, Supervision, Project Administration, Writing – Review and Editing

