## Supplemental Tables 1-6 for "COMPARATIVE GENOMICS REVEALS CANDIDATE MARKERS ASSOCIATED WITH SOMATIC CELL COUNT IN *AEROCOCCUS URINAEEQUI* FROM DAIRY COWS"

### Supplementary Table 1. Sampling metadata, assembly statistics, and genome quality metrics for all isolates included in this study

| Isolate ID | SCC group | Somatic cell count (x1000 cells/mL) | Province | Days in milk | Number of contigs | Mean sequencing depth | Genome breadth at 1× (%) | BUSCO completeness | Genome size (bp) | GC content (%) | N50 (bp) | N90 (bp) | NCBI BioSample accession |
|---|---|---|---|---|---|---|---|---|---|---|---|---|---|
| HA10200155 | High_SCC | 273 | Alberta | 354 | 36 | 162.1719 | 100 | C:97.0%[S:97.0%,D:0.0%],F:0.0%,M:3.0%,n:402 | 1989687 | 39.4 | 186141 | 29573 | SAMN56497537 |
| HA10400678 | High_SCC | 522 | Alberta | 376 | 17 | 289.7503 | 100 | C:97.0%[S:97.0%,D:0.0%],F:0.0%,M:3.0%,n:402 | 2056542 | 39.23 | 1279788 | 184760 | SAMN56497538 |
| HA10601440 | High_SCC | 253 | Alberta | 106 | 42 | 182.3352 | 100 | C:96.8%[S:96.8%,D:0.0%],F:0.0%,M:3.2%,n:402 | 2172294 | 38.92 | 121149 | 40083 | SAMN56497539 |
| HA11212362 | High_SCC | 708 | Alberta | 354 | 25 | 126.3965 | 100 | C:97.0%[S:97.0%,D:0.0%],F:0.0%,M:3.0%,n:402 | 2068901 | 39.26 | 307309 | 97877 | SAMN56497540 |
| HA30102972 | High_SCC | 793 | Quebec | 1 | 26 | 237.4592 | 100 | C:97.3%[S:97.3%,D:0.0%],F:0.0%,M:2.7%,n:402 | 1986079 | 39.29 | 191727 | 128081 | SAMN56497541 |
| HA30713017 | High_SCC | 2970 | Quebec | 414 | 41 | 86.4099 | 100 | C:97.0%[S:97.0%,D:0.0%],F:0.0%,M:3.0%,n:402 | 2022178 | 39.31 | 112032 | 45625 | SAMN56497542 |
| HA31411707 | High_SCC | 675 | Quebec | 366 | 32 | 133.336 | 100 | C:96.5%[S:96.5%,D:0.0%],F:0.5%,M:3.0%,n:402 | 2055380 | 39.17 | 169149 | 42546 | SAMN56497543 |
| HA31803533 | High_SCC | 242 | Quebec | 2 | 42 | 169.1105 | 100 | C:96.8%[S:96.8%,D:0.0%],F:0.2%,M:3.0%,n:402 | 2091754 | 39.16 | 97526 | 30394 | SAMN56497544 |
| HA32400755 | High_SCC | 5593 | Quebec | 140 | 34 | 303.0756 | 100 | C:97.0%[S:97.0%,D:0.0%],F:0.0%,M:3.0%,n:402 | 1992165 | 39.27 | 188813 | 45727 | SAMN56497545 |
| HA32600049 | High_SCC | 242 | Quebec | 285 | 41 | 158.1289 | 99.99 | C:97.0%[S:97.0%,D:0.0%],F:0.0%,M:3.0%,n:402 | 2063840 | 39.12 | 194646 | 30818 | SAMN56497546 |
| HA40407982 | High_SCC | 237 | Atlantic | 3 | 41 | 105.8309 | 99.99 | C:97.0%[S:97.0%,D:0.0%],F:0.0%,M:3.0%,n:402 | 2057962 | 39.15 | 127326 | 30445 | SAMN56497547 |
| HA40501161 | High_SCC | 1311 | Atlantic | 396 | 19 | 202.7196 | 100 | C:97.0%[S:97.0%,D:0.0%],F:0.0%,M:3.0%,n:402 | 2067178 | 39.18 | 295817 | 131448 | SAMN56497548 |
| HA41214138 | High_SCC | 1117 | Atlantic | 340 | 45 | 60.1876 | 100 | C:97.0%[S:97.0%,D:0.0%],F:0.2%,M:2.8%,n:402 | 2063001 | 38.92 | 151891 | 36534 | SAMN56497549 |
| HA41614570 | High_SCC | 213 | Atlantic | 335 | 37 | 119.8727 | 99.99 | C:96.8%[S:96.8%,D:0.0%],F:0.2%,M:3.0%,n:402 | 2093399 | 39.16 | 135697 | 34794 | SAMN56497550 |
| LA40104560 | Middle_SCC | 87 | Atlantic | 13 | 27 | 72.1282 | 100 | C:96.8%[S:96.8%,D:0.0%],F:0.2%,M:3.0%,n:402 | 2073324 | 39.29 | 484006 | 53855 | SAMN56497551 |
| LA40110646 | Low_SCC | 9 | Atlantic | 26 | 30 | 115.0342 | 100 | C:97.0%[S:97.0%,D:0.0%],F:0.0%,M:3.0%,n:402 | 2074352 | 39.34 | 253215 | 53559 | SAMN56497552 |
| LA40203423 | Low_SCC | 22 | Atlantic | 432 | 69 | 119.6084 | 100 | C:97.3%[S:97.3%,D:0.0%],F:0.0%,M:2.7%,n:402 | 2172079 | 39.02 | 91058 | 24853 | SAMN56497553 |
| LA40205342 | Low_SCC | 9 | Atlantic | 88 | 29 | 179.5468 | 100 | C:96.8%[S:96.8%,D:0.0%],F:0.2%,M:3.0%,n:402 | 2025119 | 39.13 | 189590 | 44212 | SAMN56497554 |
| LA40301365 | Low_SCC | 3 | Atlantic | 178 | 30 | 159.5861 | 100 | C:96.5%[S:96.5%,D:0.0%],F:0.5%,M:3.0%,n:402 | 2081480 | 39.15 | 214264 | 56405 | SAMN56497555 |
| LA40308630 | Low_SCC | 11 | Atlantic | 36 | 43 | 109.4849 | 100 | C:96.8%[S:96.8%,D:0.0%],F:0.2%,M:3.0%,n:402 | 2043003 | 39.29 | 100449 | 28481 | SAMN56497556 |
| LA40312170 | Low_SCC | 8 | Atlantic | 77 | 25 | 155.2535 | 100 | C:97.0%[S:97.0%,D:0.0%],F:0.0%,M:3.0%,n:402 | 1995111 | 39.27 | 265836 | 78931 | SAMN56497557 |

| | | | | | | | | | | | | | |
|---|---|---|---|---|---|---|---|---|---|---|---|---|---|
| LA40314198 | Low_SCC | 8 | Atlantic | 102 | 51 | 163.2427 | 100 | C:97.0%[S:97.0%,D:0.0%],F:0.0%,M:3.0%,n:402 | 2052845 | 39.1 | 163116 | 30822 | SAMN56497558 |
| LA40400372 | Middle_SCC | 82 | Atlantic | 302 | 40 | 141.8391 | 100 | C:97.0%[S:97.0%,D:0.0%],F:0.0%,M:3.0%,n:402 | 2078039 | 39.27 | 147550 | 37171 | SAMN56497559 |
| LA40402581 | Middle_SCC | 27 | Atlantic | 48 | 43 | 132.5503 | 99.99 | C:97.0%[S:97.0%,D:0.0%],F:0.0%,M:3.0%,n:402 | 2024852 | 39.28 | 137662 | 34318 | SAMN56497560 |
| LA40404301 | Low_SCC | 15 | Atlantic | 39 | 32 | 86.837 | 100 | C:97.0%[S:97.0%,D:0.0%],F:0.2%,M:2.8%,n:402 | 2009823 | 39.28 | 154010 | 40343 | SAMN56497561 |
| LA40405117 | Middle_SCC | 129 | Atlantic | 206 | 61 | 65.1502 | 99.99 | C:96.7%[S:96.5%,D:0.2%],F:0.5%,M:2.8%,n:402 | 2168416 | 38.99 | 119519 | 26378 | SAMN56497562 |
| LA40409436 | Low_SCC | 8 | Atlantic | 261 | 37 | 118.3135 | 100 | C:97.3%[S:97.3%,D:0.0%],F:0.0%,M:2.7%,n:402 | 2043592 | 39.31 | 124202 | 38647 | SAMN56497563 |
| LA40411057 | Middle_SCC | 63 | Atlantic | 92 | 33 | 130.5411 | 99.99 | C:97.3%[S:97.3%,D:0.0%],F:0.0%,M:2.7%,n:402 | 2039183 | 39.29 | 155804 | 43645 | SAMN56497564 |
| LA40411965 | Middle_SCC | 76 | Atlantic | 134 | 36 | 116.1575 | 100 | C:96.8%[S:96.8%,D:0.0%],F:0.2%,M:3.0%,n:402 | 2016197 | 39.32 | 127644 | 33365 | SAMN56497565 |
| LA40412443 | Low_SCC | 21 | Atlantic | 305 | 45 | 109.6219 | 100 | C:97.0%[S:97.0%,D:0.0%],F:0.0%,M:3.0%,n:402 | 2004574 | 39.36 | 95913 | 36090 | SAMN56497566 |
| LA40415659 | Low_SCC | 10 | Atlantic | 171 | 42 | 132.4009 | 100 | C:96.8%[S:96.8%,D:0.0%],F:0.5%,M:2.7%,n:402 | 2037988 | 39.25 | 194619 | 36678 | SAMN56497567 |
| LA40501253 | Low_SCC | 6 | Atlantic | 70 | 21 | 60.9234 | 99.99 | C:96.8%[S:96.8%,D:0.0%],F:0.2%,M:3.0%,n:402 | 2023525 | 39.43 | 254127 | 78131 | SAMN56497568 |
| LA40501475 | Low_SCC | 11 | Atlantic | 75 | 33 | 119.4798 | 100 | C:97.0%[S:97.0%,D:0.0%],F:0.0%,M:3.0%,n:402 | 2078645 | 39.33 | 182120 | 50113 | SAMN56497569 |
| LA40501536 | Middle_SCC | 28 | Atlantic | 43 | 28 | 55.6495 | 100 | C:97.0%[S:97.0%,D:0.0%],F:0.0%,M:3.0%,n:402 | 2096110 | 39.33 | 189943 | 46885 | SAMN56497570 |
| LA40501901 | Low_SCC | 11 | Atlantic | 89 | 20 | 122.5118 | 100 | C:97.0%[S:97.0%,D:0.0%],F:0.0%,M:3.0%,n:402 | 2047998 | 39.43 | 514980 | 78288 | SAMN56497571 |
| LA40504940 | Middle_SCC | 33 | Atlantic | 182 | 30 | 105.4686 | 100 | C:97.0%[S:97.0%,D:0.0%],F:0.0%,M:3.0%,n:402 | 2089457 | 39.34 | 211390 | 78083 | SAMN56497572 |
| LA40505152 | Low_SCC | 5 | Atlantic | 36 | 27 | 117.2736 | 100 | C:97.0%[S:97.0%,D:0.0%],F:0.0%,M:3.0%,n:402 | 2114410 | 39.25 | 264414 | 98816 | SAMN56497573 |
| LA40510880 | Low_SCC | 4 | Atlantic | 40 | 50 | 93.3456 | 100 | C:96.8%[S:96.8%,D:0.0%],F:0.2%,M:3.0%,n:402 | 2061189 | 39.18 | 106750 | 26150 | SAMN56497574 |
| LA40511672 | Low_SCC | 5 | Atlantic | 49 | 19 | 136.6987 | 100 | C:97.3%[S:97.3%,D:0.0%],F:0.0%,M:2.7%,n:402 | 2023276 | 39.43 | 424554 | 73429 | SAMN56497575 |
| LA40511863 | Low_SCC | 15 | Atlantic | 136 | 24 | 118.1026 | 100 | C:97.0%[S:97.0%,D:0.0%],F:0.0%,M:3.0%,n:402 | 2058461 | 39.37 | 253495 | 54553 | SAMN56497576 |
| LA40606965 | Low_SCC | 5 | Atlantic | 75 | 43 | 192.6498 | 100 | C:97.0%[S:97.0%,D:0.0%],F:0.0%,M:3.0%,n:402 | 2032693 | 39.28 | 102752 | 43214 | SAMN56497577 |
| LA40704494 | Low_SCC | 11 | Atlantic | 402 | 30 | 86.3382 | 99.99 | C:97.0%[S:97.0%,D:0.0%],F:0.0%,M:3.0%,n:402 | 2022729 | 39.31 | 175543 | 68600 | SAMN56497578 |
| LA40709642 | Middle_SCC | 136 | Atlantic | 310 | 36 | 57.0676 | 100 | C:96.8%[S:96.8%,D:0.0%],F:0.2%,M:3.0%,n:402 | 2016162 | 39.31 | 223148 | 44688 | SAMN56497579 |
| LA40710228 | Low_SCC | 7 | Atlantic | 137 | 43 | 103.1924 | 100 | C:97.0%[S:97.0%,D:0.0%],F:0.0%,M:3.0%,n:402 | 2087511 | 39.28 | 192074 | 58310 | SAMN56497580 |
| LA40710419 | Low_SCC | 7 | Atlantic | 103 | 49 | 106.3987 | 99.99 | C:97.0%[S:97.0%,D:0.0%],F:0.0%,M:3.0%,n:402 | 2154179 | 39.26 | 217895 | 77313 | SAMN56497581 |
| LA40712710 | Low_SCC | 13 | Atlantic | 47 | 44 | 103.1675 | 100 | C:97.0%[S:97.0%,D:0.0%],F:0.0%,M:3.0%,n:402 | 2075663 | 39.34 | 251578 | 29782 | SAMN56497582 |
| LA40714578 | Low_SCC | 21 | Atlantic | 10 | 43 | 115.8637 | 99.99 | C:96.8%[S:96.8%,D:0.0%],F:0.0%,M:3.2%,n:402 | 2123820 | 39.23 | 166657 | 33668 | SAMN56497583 |
| LA40715803 | Low_SCC | 12 | Atlantic | 10 | 27 | 147.5414 | 99.98 | C:97.0%[S:97.0%,D:0.0%],F:0.0%,M:3.0%,n:402 | 2089800 | 39.35 | 253362 | 67666 | SAMN56497584 |
| LA40716558 | Low_SCC | 12 | Atlantic | 234 | 36 | 142.081 | 100 | C:97.0%[S:97.0%,D:0.0%],F:0.0%,M:3.0%,n:402 | 2086444 | 39.3 | 141701 | 45990 | SAMN56497585 |

| | | | | | | | | | | | | | |
|---|---|---|---|---|---|---|---|---|---|---|---|---|---|
| LA40907949 | Low_SCC | 18 | Atlantic | 144 | 47 | 176.2545 | 99.99 | C:96.8%[S:96.8%,D:0.0%],F:0.2%,M:3.0%,n:402 | 2028601 | 39.4 | 103430 | 35031 | SAMN56497586 |
| LA40915159 | Low_SCC | 8 | Atlantic | 80 | 31 | 83.4406 | 100 | C:97.0%[S:97.0%,D:0.0%],F:0.0%,M:3.0%,n:402 | 2039790 | 39.43 | 175804 | 56679 | SAMN56497587 |
| LA41000373 | Low_SCC | 17 | Atlantic | 260 | 28 | 56.3189 | 100 | C:97.0%[S:97.0%,D:0.0%],F:0.0%,M:3.0%,n:402 | 2019608 | 39.18 | 168703 | 88751 | SAMN56497588 |
| LA41103333 | Low_SCC | 23 | Atlantic | 15 | 14 | 102.822 | 100 | C:97.0%[S:96.8%,D:0.2%],F:0.0%,M:3.0%,n:402 | 2090628 | 39.11 | 1234733 | 184246 | SAMN56497589 |
| LA41213339 | Low_SCC | 4 | Atlantic | 152 | 25 | 113.2767 | 99.99 | C:97.0%[S:97.0%,D:0.0%],F:0.0%,M:3.0%,n:402 | 2157619 | 38.82 | 254306 | 158627 | SAMN56497590 |
| LA41213490 | Low_SCC | 10 | Atlantic | 122 | 31 | 158.9613 | 100 | C:97.0%[S:97.0%,D:0.0%],F:0.2%,M:2.8%,n:402 | 1996904 | 39.39 | 186335 | 61240 | SAMN56497591 |
| LA41300022 | Low_SCC | 16 | Atlantic | 413 | 11 | 94.386 | 100 | C:97.0%[S:97.0%,D:0.0%],F:0.0%,M:3.0%,n:402 | 2019774 | 39.28 | 301483 | 188282 | SAMN56497592 |
| LA41407103 | Low_SCC | 9 | Atlantic | 46 | 25 | 348.2597 | 100 | C:97.0%[S:97.0%,D:0.0%],F:0.0%,M:3.0%,n:402 | 1981280 | 39.33 | 222345 | 77413 | SAMN56497593 |
| LA41502228 | Low_SCC | 5 | Atlantic | 112 | 13 | 200.8327 | 100 | C:97.0%[S:97.0%,D:0.0%],F:0.0%,M:3.0%,n:402 | 2027003 | 39.4 | 270504 | 173686 | SAMN56497594 |
| LA41600948 | Middle_SCC | 40 | Atlantic | 191 | 35 | 54.7807 | 100 | C:97.0%[S:97.0%,D:0.0%],F:0.0%,M:3.0%,n:402 | 2050273 | 39.16 | 155840 | 35215 | SAMN56497595 |
| LA41601525 | Middle_SCC | 138 | Atlantic | 218 | 38 | 87.743 | 100 | C:97.0%[S:97.0%,D:0.0%],F:0.0%,M:3.0%,n:402 | 2083696 | 39.07 | 173762 | 28127 | SAMN56497596 |
| LA41602041 | Low_SCC | 15 | Atlantic | 229 | 34 | 109.4912 | 100 | C:97.0%[S:97.0%,D:0.0%],F:0.0%,M:3.0%,n:402 | 2004946 | 39.24 | 245390 | 39562 | SAMN56497597 |
| LA41604342 | Low_SCC | 6 | Atlantic | 42 | 45 | 192.0062 | 100 | C:97.0%[S:97.0%,D:0.0%],F:0.0%,M:3.0%,n:402 | 2007890 | 39.28 | 99768 | 36586 | SAMN56497598 |
| LA41604571 | Low_SCC | 13 | Atlantic | 110 | 42 | 131.7912 | 100 | C:97.0%[S:97.0%,D:0.0%],F:0.0%,M:3.0%,n:402 | 2041198 | 39.32 | 120616 | 38647 | SAMN56497599 |
| LA41606049 | Middle_SCC | 74 | Atlantic | 322 | 38 | 113.9079 | 99.99 | C:96.8%[S:96.8%,D:0.0%],F:0.2%,M:3.0%,n:402 | 2043852 | 39.23 | 151955 | 43824 | SAMN56497600 |
| LA41608630 | Low_SCC | 7 | Atlantic | 37 | 43 | 131.2167 | 99.98 | C:97.3%[S:97.3%,D:0.0%],F:0.0%,M:2.7%,n:402 | 2074117 | 39.19 | 108660 | 53672 | SAMN56497601 |
| LA41614549 | Middle_SCC | 52 | Atlantic | 215 | 35 | 154.4808 | 100 | C:96.8%[S:96.8%,D:0.0%],F:0.2%,M:3.0%,n:402 | 2049758 | 39.31 | 147010 | 48617 | SAMN56497602 |
| LA41700211 | Middle_SCC | 72 | Atlantic | 470 | 35 | 100.4647 | 100 | C:97.0%[S:97.0%,D:0.0%],F:0.0%,M:3.0%,n:402 | 2062020 | 39.13 | 143926 | 46190 | SAMN56497603 |
| LA41703205 | Middle_SCC | 45 | Atlantic | 190 | 31 | 68.1549 | 100 | C:96.8%[S:96.8%,D:0.0%],F:0.2%,M:3.0%,n:402 | 2024870 | 39.2 | 145636 | 42123 | SAMN56497604 |
| LA41801734 | Low_SCC | 25 | Atlantic | 103 | 17 | 146.0364 | 100 | C:96.8%[S:96.8%,D:0.0%],F:0.2%,M:3.0%,n:402 | 2067208 | 39.15 | 310494 | 209256 | SAMN56497605 |
| LA41815540 | Low_SCC | 17 | Atlantic | 239 | 12 | 133.3591 | 100 | C:97.0%[S:97.0%,D:0.0%],F:0.0%,M:3.0%,n:402 | 1996227 | 39.41 | 300510 | 133048 | SAMN56497606 |
| LA2069Q4-1 | Low_SCC | 6 | Quebec | NA | 46 | 36.549 | 100 | C:97.0%[S:97.0%,D:0.0%],F:0.0%,M:3.0%,n:402 | 2017094 | 39.32 | 93595 | 32596 | SAMN56497607 |
