## Supplemental Figure 1 for "COMPARATIVE GENOMICS REVEALS CANDIDATE MARKERS ASSOCIATED WITH SOMATIC CELL COUNT IN *AEROCOCCUS URINAEEQUI* FROM DAIRY COWS"

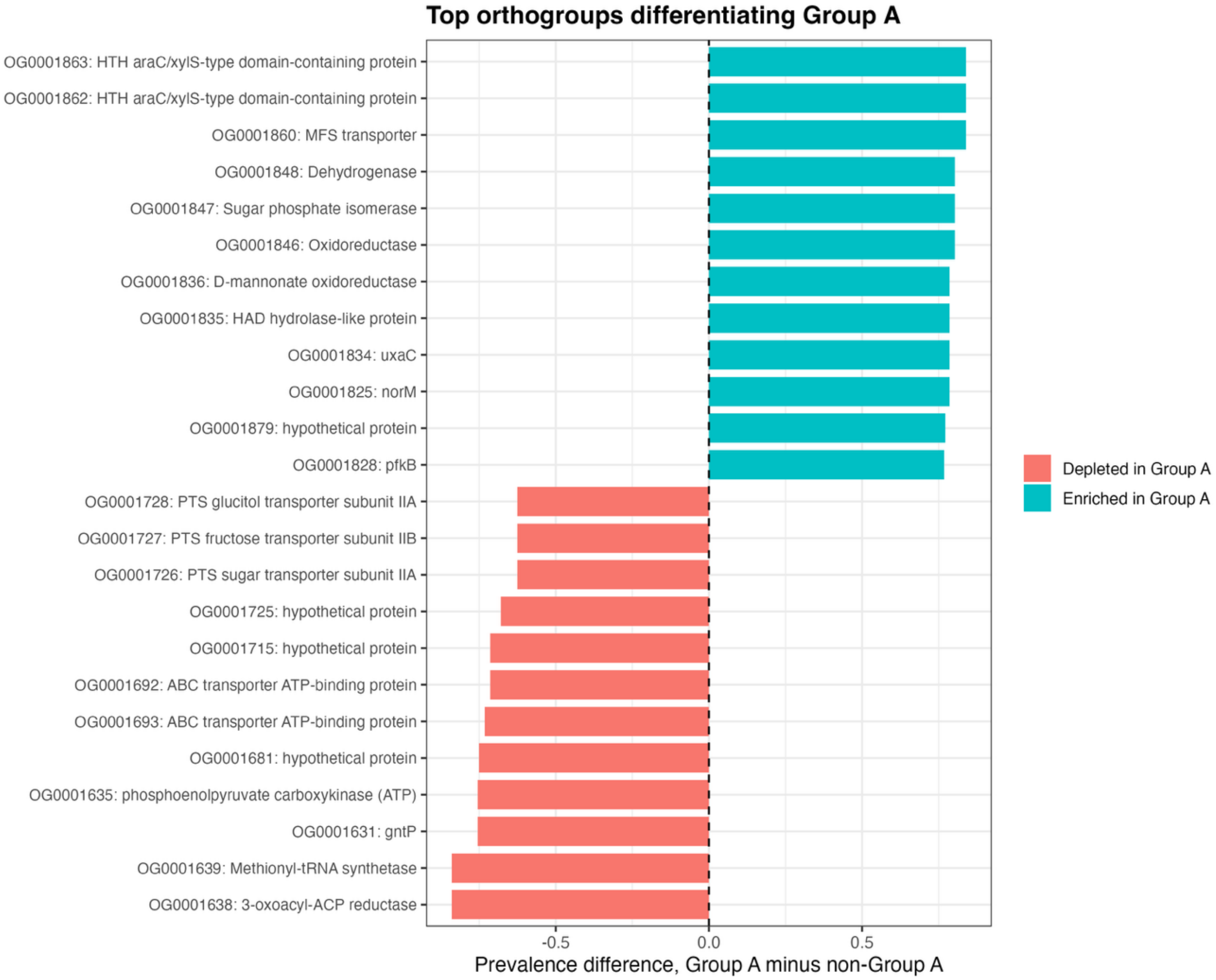


**Supplementary Figure 1. Top orthogroups enriched or depleted in Group A relative to non-Group A isolates.** Horizontal bar plot showing the top significant orthogroups differentiating Group A from non-Group A isolates. Bars represent prevalence difference, calculated as prevalence in Group A minus prevalence in non-Group A. Positive values indicate enrichment in Group A, whereas negative values indicate depletion in Group A. OGs were compared using two-sided Fisher’s exact tests with Benjamini-Hochberg false discovery rate correction. Only orthogroups with adjusted $P < 0.05$ were considered, and the top orthogroups in each direction were selected for plotting based on absolute prevalence difference.
